# Shamonda virus in *Culicoides* biting midges in Germany in 2026

**DOI:** 10.64898/2026.12.09.772471

**Authors:** Sophie Zeiske, Anja Voigt, Lisa Wiebe, Dorothee Scheuch, Franziska Sick, Martin Beer, Helge Kampen, Doreen Werner, Kerstin Wernike

## Abstract

Following the initial detection of Shamonda virus (SHAV) in Switzerland, France and Germany in July 2026, *Culicoides* biting midges caught in southern Germany since March 2026 were tested for both European SHAV clades (SHAV-EU1 and SHAV-EU2) as well as for other *Culicoides*-borne viruses circulating in Europe. The insects were collected from March to August 2026 using UV-light traps on 24 livestock farms. A total of 93,562 *Culicoides* were morphologically identified, pooled, and tested for viral RNA. Biting midge species included in positive pools were genetically identified.

SHAV-EU1 clade RNA was detected in 78 of 2,575 *Culicoides* pools (3.0%) collected from June to August 2026. The earliest positive pool was collected on 7 June. The majority of the SHAV-EU1 RNA-positive pools belonged to the subgenus *Avaritia* Fox, while only one pool belonged to the subgenus *Culicoides* Latreille. None of the tested pools were positive for SHAV-EU2, Schmallenberg virus, bluetongue virus or epizootic haemorrhagic disease virus. These findings indicate that SHAV-EU1 was present in southern Germany by 7 June 2026 and provide evidence of its efficient circulation there during the summer, with most detections in *Culicoides* specimens of the subgenus *Avaritia*.

## Introduction

In summer 2026, two clades of Shamonda virus (SHAV-EU1 and SHAV-EU2), an orthobunyavirus (family *Peribunyaviridae*) of the Simbu serogroup appeared in Europe [1–4]. While SHAV-EU1 first emerged in France, Switzerland and southern Germany [1], SHAV-EU2 was initially reported in north-western Germany [2]. Both virus clades were found in ruminants, such as cattle, sheep and goats [2]. Affected cattle showed fever, diarrhoea and loss of milk production [1,5], and SHAV RNA was subsequently also detected in aborted foetuses [3]. In addition to ruminants, SHAV-EU1 was found in brain samples of horses that showed neurological symptoms [6,7] and in an immunocompromised person, that had died of an encephalitis in France [8].

Within the Simbu serogroup, SHAV belongs to the virus species *Orthobunyavirus schmallenbergense*, alongside Schmallenberg virus (SBV), which first emerged in Germany in 2011, spread very rapidly throughout Europe and established an enzootic status. Like other viruses of the Simbu serogroup, SBV is transmitted by *Culicoides* biting midges (order Diptera, family Ceratopogonidae) [9,10]. These have a size of one to three millimetres in length and show a seasonal activity pattern with peak activity in summer and early autumn in mild climatic regions, such as Germany [11]. Only female *Culicoides* are hematophagous and can transmit pathogens to the vertebrate hosts [11]. The most prevalent species in livestock-associated habitats in Germany belong to the subgenus *Avaritia* Fox, 1955 and the subgenus *Culicoides* Latreille, 1809 [12,13]. In addition to SBV, they also spread orbiviruses in Europe, including the bluetongue virus (BTV) and the epizootic haemorrhagic disease virus (EHDV), which both affect ruminants [14,15].

Until its recent detection in Europe, SHAV was found in Africa [16,17], Asia [18] and Australia [19]. SHAV had been detected in several *Culicoides* species non-native to central Europe [20–22]. However, in a recently published study, SHAV-EU1 was detected in pooled *Culicoides* collected from August to September 2026 in Switzerland [23]. In this study, we conducted a larger and more comprehensive investigation by utilising the resources of our long-running biting midge monitoring programme [24]. This included examining *Culicoides* captured since March 2026, i.e. months before the first clinical signs of SHAV infection appeared in ruminants in June 2026. The aim of this study was to monitor the infection prevalence of *Culicoides*-borne viruses over the course of the vector season in southern Germany and to investigate which *Culicoides* species are involved in the spread of SHAV.

## Materials and Methods

The German biting midge monitoring programme of *Culicoides* in Germany was established in 2019. The methods for *Culicoides* trapping, identification and molecular biological examination were published in a previous study [24]. Following the first detection of SHAV infections in ruminants in southern Germany in July 2026, *Culicoides* collected since March 2026 in the south of Germany in the federal states of Bavaria and Baden-Wuerttemberg were screened for the genomes of SBV, BTV, EHDV and the novel SHAV variants. From March to July, *Culicoides* had been trapped weekly and in August 2026 daily on 24 livestock farms keeping cattle, sheep or horses. The trapping was carried out with UV-light BG-Sentinel traps (Biogents AG, Regensburg, Germany), with the traps being placed inside of the farm buildings in close proximity to the animals. Exceptions were the trapping sites “Fröhnd” and “Alling” where the traps were placed outside of the farm building. The caught insects were stored in 80% ethanol and kept in a dark room for conservation.

All collected *Culicoides* were examined under a stereomicroscope (Leica model M205 C; Leica Microsystems GmbH, Wetzlar, Germany) while other insect-bycatch was sorted out. As not all *Culicoides* females of species native to Germany can be differentiated morphologically, they were preliminarily only identified at subgenus level as either subgenus *Avaritia* Fox, subgenus *Culicoides* Latreille or other subgenera, using the keys of Mathieu et al. [25] and Delécolle [26]. After morphological identification, only females of the subgenera *Avarita* and *Culicoides* were further processed. After pooling with up to 50 individuals per pool, according to subgenus, trapping date and trapping site, nucleic acid extraction was carried out according to described protocols [24]. Nucleic acids of the *Culicoides* pools were tested in previously published real-time RT-PCRs including an S-segment based real-time RT-PCR for SBV and SHAV-EU2 [2,27] and a multiplex RT-PCR for the detection of BTV and EHDV [28]. Samples positive in the S-segment based PCR would have been tested by an M-segment based SBV-specific real-time RT-PCR [29]. For the detection of RNA of both SHAV clades, the samples were additionally tested in a generic real-time RT-PCR for the detection of Simbu serogroup viruses (Pan-Simbu PCR) [30]. For every sample that tested positive in the Pan-Simbu PCR, two real-time RT PCRs for the differentiation of SHAV-EU1 und SHAV-EU2 M-and L-segments were performed as described [31], with a minor modification concerning the internal control. Here, we applied an internal control, that had been added prior to nucleic acid extraction and can be detected using previously published primers [32].

Species within viral RNA-positive *Culicoides* pools were identified by real-time PCR for pools of the subgenus *Avaritia* [33] and by conventional PCR for pools of the subgenus *Culicoides* [34].

## Results

From March to August 2026, 93,562 individual female *Culicoides* were morphologically identified, sorted into 2,575 pools, and subsequently examined for the various *Culicoides*-borne viruses circulating in central Europe (Table 1). A total of 78 pools (3.0%) tested positive in the Pan-Simbu PCR, and in 76 of those pools, RNA of the SHAV-EU1 M- and L-segments was detected (Table 2). Overall SHAV-EU1 RNA was found in *Culicoides* from 11 out of 24 monitored livestock farms (Figure 2). Ten of those farms keep cattle and one keeps horses (Table 2). All pools from March, April and May were negative for SHAV RNA (Figure 2). The seasonally first pool positive for SHAV-EU1 RNA was collected on 7 June, and the peak of SHAV-EU1 circulation in the field-caught *Culicoides* was reached in August, with 68 pools out of 368 tested pools scoring positive (18.5%) (Figure 2). None of the pools tested positive for the genomes of SBV, BTV and EHDV.

**Figure 1.**
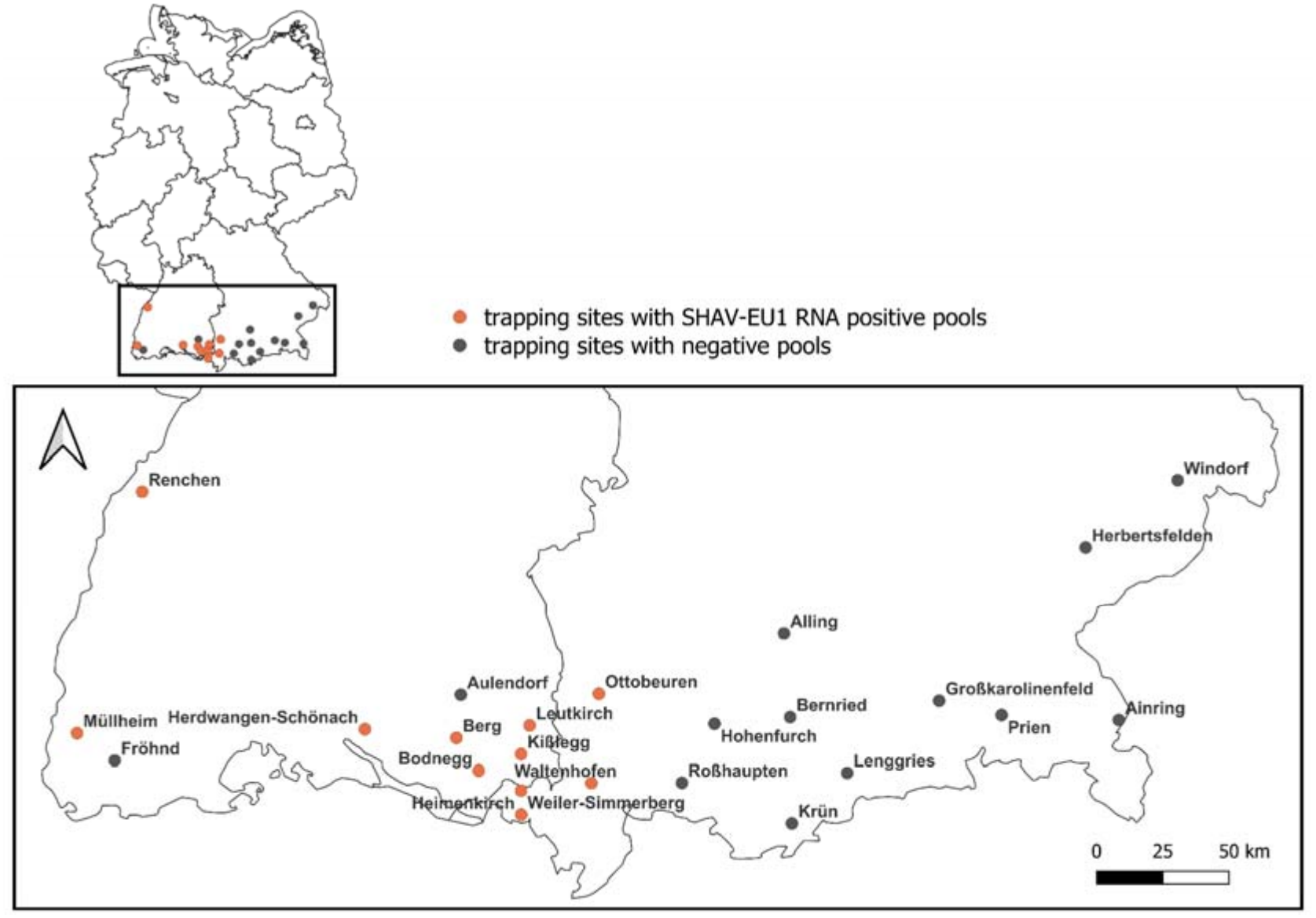
Location of trapping sites where *Culicoides* were caught from March to August 2026. The grey dots represent trapping sites without virus detection while the orange dots represent trapping sites with detection of SHAV-EU1 RNA. Map of Germany was retrieved from the German Federal Agency for Cartography and Geodesy, data set Verwaltungsgebiete 1:2 500 000, Stand 31.12. (VG2500 31.12.) (https://gdz.bkg.bund.de/index.php/default/open-data/verwaltungsgebiete-1-2-500-000-stand-31-12-vg2500-12-31.html), data license Germany– attribution–Version 2.0 (https://www.govdata.de/dl-de/by-2-0)

**Figure 2.**
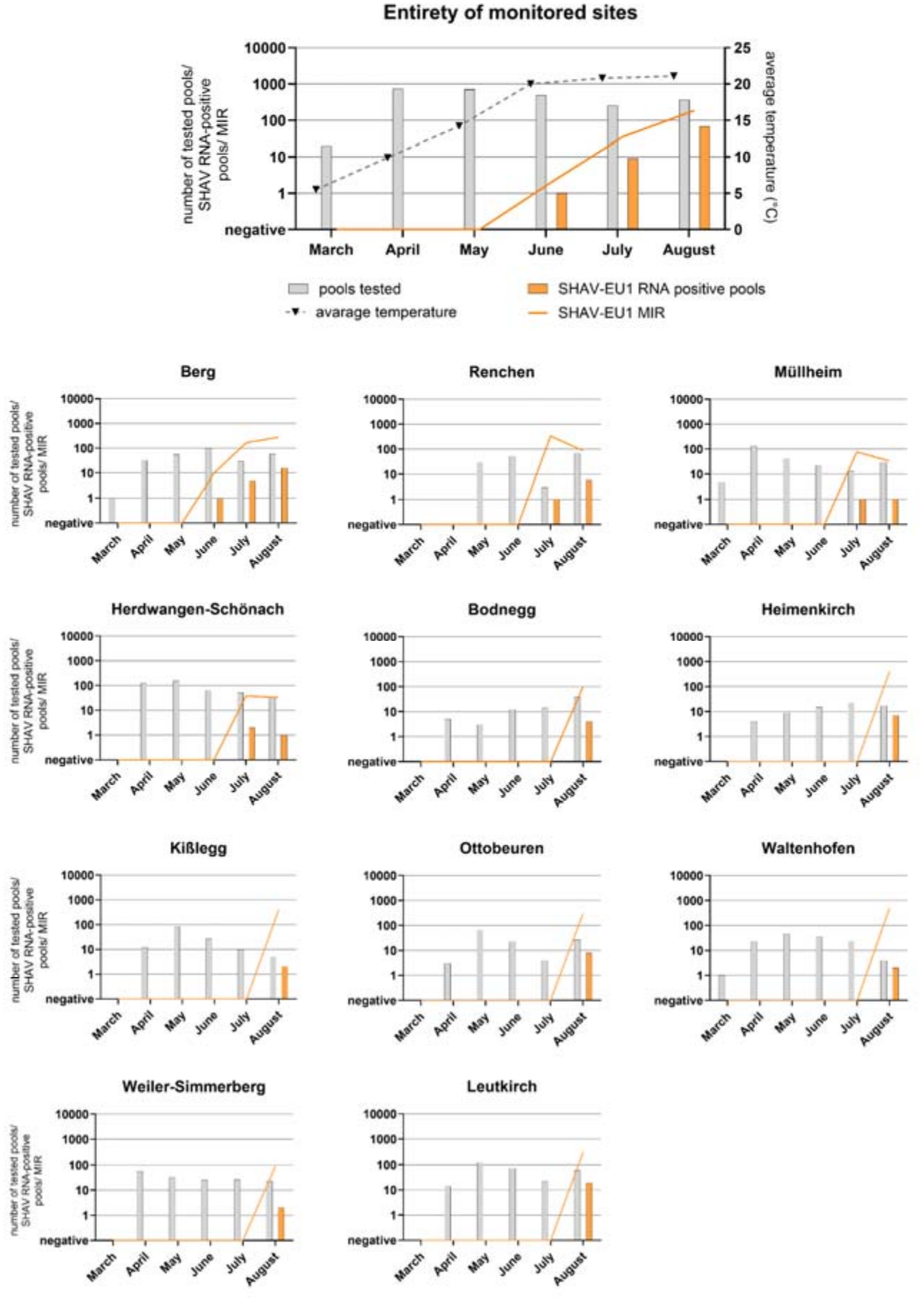
Number of monthly tested *Culicoides* pools and SHAV-EU1 RNA-positive pools for the entire monitored sites and for each individual site. The grey bars represent the number of tested *Culicoides* pools and the orange bar represents the number of SHAV-EU1-RNA-postive pools. The average monthly temperature in the monitored federal states is displayed as a dotted line (source: Deutscher Wetterdienst). To visualise monthly changes in SHAV-EU1 circulation, the minimum infection rate (MIR) was calculated by dividing the number of positive pools by the number of tested pools, then multiplying by 1000. The MIR is displayed by the orange line.

**Table 1.** Number of tested *Culicoides* individuals and pools as well as average pool size and number of SHAV-EU1 RNA-positive pools obtained for the collection period March to August 2026.

| Month | No. of trapping sites | No. of tested *Culicoides* individuals | No. of tested *Culicoides* pools | Average pool size | No. of SHAV-EU1 RNA-positive pools |
|---|---|---|---|---|---|
| March | 9 | 157 | 20 | 7.9 | 0 |
| April | 21 | 28,436 | 734 | 38.7 | 0 |
| May | 14 | 29,876 | 707 | 42.3 | 0 |
| June | 13 | 19,133 | 490 | 39.1 | 1 |
| July | 13 | 7,582 | 255 | 29.7 | 9 |
| August | 12 | 8,374 | 368 | 22.8 | 68 |

**Table 2.**
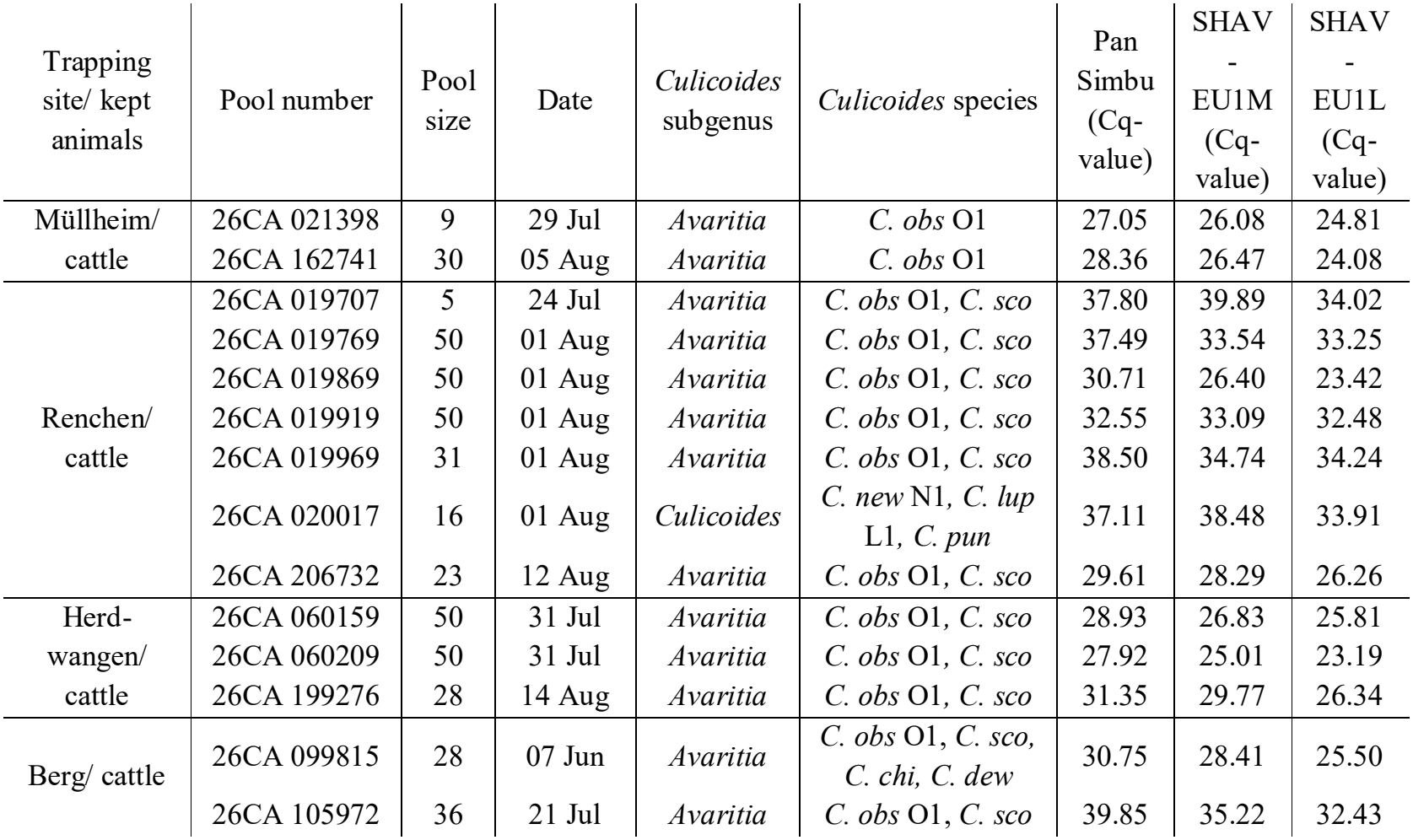
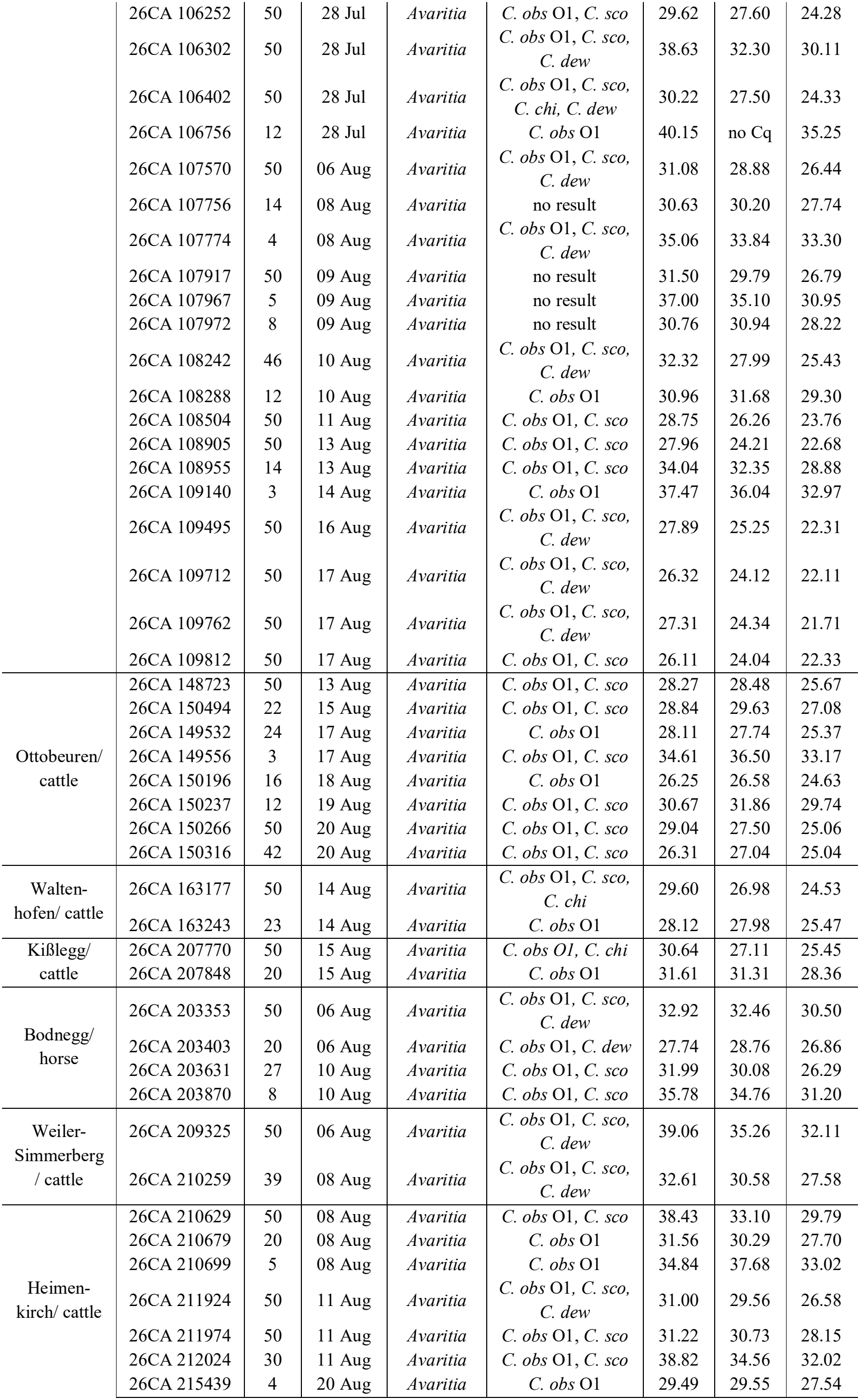
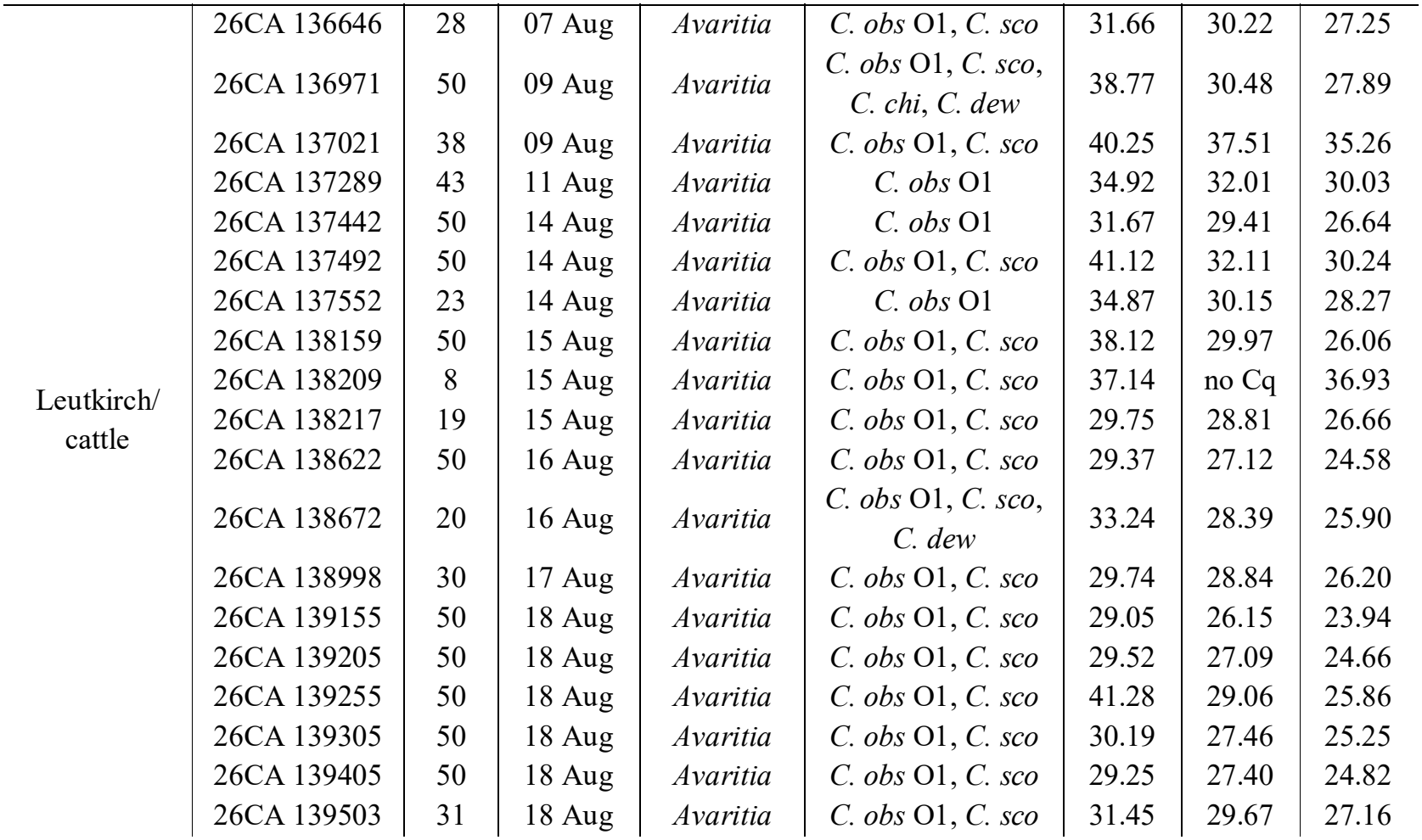
Information about all SHAV-EU1 RNA-positive *Culicoides* pools. The abbreviation *C. obs* O1 stands for *Culicoides obsoletus* clade O1, *C. sco* stands for *Culicoides scoticus*, *C. dew* stands for *Culicoides dewulfi*, *C. chi* stands for *Culicoides chiopterus*, *C. new* N1 stands for *Culicoides newsteadi* haplotype N1, *C. lup* L1 stands for *Culicoides lupicaris* haplotype L1 and *C. pun* stands for *Culicoides punctatus*.

| Trapping site/ kept animals | Pool number | Pool size | Date | *Culicoides* subgenus | *Culicoides* species | Pan Simbu (Cq-value) | SHAV-EU1M (Cq-value) | SHAV-EU1L (Cq-value) |
|---|---|---|---|---|---|---|---|---|
| Müllheim/ cattle | 26CA 021398 | 9 | 29 Jul | *Avaritia* | *C. obs* O1 | 27.05 | 26.08 | 24.81 |
|  | 26CA 162741 | 30 | 05 Aug | *Avaritia* | *C. obs* O1 | 28.36 | 26.47 | 24.08 |
| Renchen/ cattle | 26CA 019707 | 5 | 24 Jul | *Avaritia* | *C. obs* O1, *C. sco* | 37.80 | 39.89 | 34.02 |
|  | 26CA 019769 | 50 | 01 Aug | *Avaritia* | *C. obs* O1, *C. sco* | 37.49 | 33.54 | 33.25 |
|  | 26CA 019869 | 50 | 01 Aug | *Avaritia* | *C. obs* O1, *C. sco* | 30.71 | 26.40 | 23.42 |
|  | 26CA 019919 | 50 | 01 Aug | *Avaritia* | *C. obs* O1, *C. sco* | 32.55 | 33.09 | 32.48 |
|  | 26CA 019969 | 31 | 01 Aug | *Avaritia* | *C. obs* O1, *C. sco* | 38.50 | 34.74 | 34.24 |
|  | 26CA 020017 | 16 | 01 Aug | *Culicoides* | *C. new* N1, *C. lup* L1, *C. pun* | 37.11 | 38.48 | 33.91 |
|  | 26CA 206732 | 23 | 12 Aug | *Avaritia* | *C. obs* O1, *C. sco* | 29.61 | 28.29 | 26.26 |
| Herd-wangen/ cattle | 26CA 060159 | 50 | 31 Jul | *Avaritia* | *C. obs* O1, *C. sco* | 28.93 | 26.83 | 25.81 |
|  | 26CA 060209 | 50 | 31 Jul | *Avaritia* | *C. obs* O1, *C. sco* | 27.92 | 25.01 | 23.19 |
|  | 26CA 199276 | 28 | 14 Aug | *Avaritia* | *C. obs* O1, *C. sco* | 31.35 | 29.77 | 26.34 |
| Berg/ cattle | 26CA 099815 | 28 | 07 Jun | *Avaritia* | *C. obs* O1, *C. sco, C. chi, C. dew* | 30.75 | 28.41 | 25.50 |
|  | 26CA 105972 | 36 | 21 Jul | *Avaritia* | *C. obs* O1, *C. sco* | 39.85 | 35.22 | 32.43 |
|  | 26CA 106252 | 50 | 28 Jul | *Avaritia* | *C. obs* O1, *C. sco* | 29.62 | 27.60 | 24.28 |
|  | 26CA 106302 | 50 | 28 Jul | *Avaritia* | *C. obs* O1, *C. sco, C. dew* | 38.63 | 32.30 | 30.11 |
|  | 26CA 106402 | 50 | 28 Jul | *Avaritia* | *C. obs* O1, *C. sco, C. chi, C. dew* | 30.22 | 27.50 | 24.33 |
|  | 26CA 106756 | 12 | 28 Jul | *Avaritia* | *C. obs* O1 | 40.15 | no Cq | 35.25 |
|  | 26CA 107570 | 50 | 06 Aug | *Avaritia* | *C. obs* O1, *C. sco, C. dew* | 31.08 | 28.88 | 26.44 |
|  | 26CA 107756 | 14 | 08 Aug | *Avaritia* | no result | 30.63 | 30.20 | 27.74 |
|  | 26CA 107774 | 4 | 08 Aug | *Avaritia* | *C. obs* O1, *C. sco, C. dew* | 35.06 | 33.84 | 33.30 |
|  | 26CA 107917 | 50 | 09 Aug | *Avaritia* | no result | 31.50 | 29.79 | 26.79 |
|  | 26CA 107967 | 5 | 09 Aug | *Avaritia* | no result | 37.00 | 35.10 | 30.95 |
|  | 26CA 107972 | 8 | 09 Aug | *Avaritia* | no result | 30.76 | 30.94 | 28.22 |
|  | 26CA 108242 | 46 | 10 Aug | *Avaritia* | *C. obs* O1, *C. sco, C. dew* | 32.32 | 27.99 | 25.43 |
|  | 26CA 108288 | 12 | 10 Aug | *Avaritia* | *C. obs* O1 | 30.96 | 31.68 | 29.30 |
|  | 26CA 108504 | 50 | 11 Aug | *Avaritia* | *C. obs* O1, *C. sco* | 28.75 | 26.26 | 23.76 |
|  | 26CA 108905 | 50 | 13 Aug | *Avaritia* | *C. obs* O1, *C. sco* | 27.96 | 24.21 | 22.68 |
|  | 26CA 108955 | 14 | 13 Aug | *Avaritia* | *C. obs* O1, *C. sco* | 34.04 | 32.35 | 28.88 |
|  | 26CA 109140 | 3 | 14 Aug | *Avaritia* | *C. obs* O1 | 37.47 | 36.04 | 32.97 |
|  | 26CA 109495 | 50 | 16 Aug | *Avaritia* | *C. obs* O1, *C. sco, C. dew* | 27.89 | 25.25 | 22.31 |
|  | 26CA 109712 | 50 | 17 Aug | *Avaritia* | *C. obs* O1, *C. sco, C. dew* | 26.32 | 24.12 | 22.11 |
|  | 26CA 109762 | 50 | 17 Aug | *Avaritia* | *C. obs* O1, *C. sco, C. dew* | 27.31 | 24.34 | 21.71 |
|  | 26CA 109812 | 50 | 17 Aug | *Avaritia* | *C. obs* O1, *C. sco* | 26.11 | 24.04 | 22.33 |
| Ottobeuren/ cattle | 26CA 148723 | 50 | 13 Aug | *Avaritia* | *C. obs* O1, *C. sco* | 28.27 | 28.48 | 25.67 |
|  | 26CA 150494 | 22 | 15 Aug | *Avaritia* | *C. obs* O1, *C. sco* | 28.84 | 29.63 | 27.08 |
|  | 26CA 149532 | 24 | 17 Aug | *Avaritia* | *C. obs* O1 | 28.11 | 27.74 | 25.37 |
|  | 26CA 149556 | 3 | 17 Aug | *Avaritia* | *C. obs* O1, *C. sco* | 34.61 | 36.50 | 33.17 |
|  | 26CA 150196 | 16 | 18 Aug | *Avaritia* | *C. obs* O1 | 26.25 | 26.58 | 24.63 |
|  | 26CA 150237 | 12 | 19 Aug | *Avaritia* | *C. obs* O1, *C. sco* | 30.67 | 31.86 | 29.74 |
|  | 26CA 150266 | 50 | 20 Aug | *Avaritia* | *C. obs* O1, *C. sco* | 29.04 | 27.50 | 25.06 |
|  | 26CA 150316 | 42 | 20 Aug | *Avaritia* | *C. obs* O1, *C. sco* | 26.31 | 27.04 | 25.04 |
| Walten-hofen/ cattle | 26CA 163177 | 50 | 14 Aug | *Avaritia* | *C. obs* O1, *C. sco, C. chi* | 29.60 | 26.98 | 24.53 |
|  | 26CA 163243 | 23 | 14 Aug | *Avaritia* | *C. obs* O1 | 28.12 | 27.98 | 25.47 |
| Kißlegg/ cattle | 26CA 207770 | 50 | 15 Aug | *Avaritia* | *C. obs O1, C. chi* | 30.64 | 27.11 | 25.45 |
|  | 26CA 207848 | 20 | 15 Aug | *Avaritia* | *C. obs* O1 | 31.61 | 31.31 | 28.36 |
| Bodnegg/ horse | 26CA 203353 | 50 | 06 Aug | *Avaritia* | *C. obs* O1, *C. sco, C. dew* | 32.92 | 32.46 | 30.50 |
|  | 26CA 203403 | 20 | 06 Aug | *Avaritia* | *C. obs* O1, *C. dew* | 27.74 | 28.76 | 26.86 |
|  | 26CA 203631 | 27 | 10 Aug | *Avaritia* | *C. obs* O1, *C. sco* | 31.99 | 30.08 | 26.29 |
|  | 26CA 203870 | 8 | 10 Aug | *Avaritia* | *C. obs* O1, *C. sco* | 35.78 | 34.76 | 31.20 |
| Weiler-Simmerberg/ cattle | 26CA 209325 | 50 | 06 Aug | *Avaritia* | *C. obs* O1, *C. sco, C. dew* | 39.06 | 35.26 | 32.11 |
|  | 26CA 210259 | 39 | 08 Aug | *Avaritia* | *C. obs* O1, *C. sco, C. dew* | 32.61 | 30.58 | 27.58 |
| Heimen-kirch/ cattle | 26CA 210629 | 50 | 08 Aug | *Avaritia* | *C. obs* O1, *C. sco* | 38.43 | 33.10 | 29.79 |
|  | 26CA 210679 | 20 | 08 Aug | *Avaritia* | *C. obs* O1 | 31.56 | 30.29 | 27.70 |
|  | 26CA 210699 | 5 | 08 Aug | *Avaritia* | *C. obs* O1 | 34.84 | 37.68 | 33.02 |
|  | 26CA 211924 | 50 | 11 Aug | *Avaritia* | *C. obs* O1, *C. sco, C. dew* | 31.00 | 29.56 | 26.58 |
|  | 26CA 211974 | 50 | 11 Aug | *Avaritia* | *C. obs* O1, *C. sco* | 31.22 | 30.73 | 28.15 |
|  | 26CA 212024 | 30 | 11 Aug | *Avaritia* | *C. obs* O1, *C. sco* | 38.82 | 34.56 | 32.02 |
|  | 26CA 215439 | 4 | 20 Aug | *Avaritia* | *C. obs* O1 | 29.49 | 29.55 | 27.54 |
| Leutkirch/ cattle | 26CA 136646 | 28 | 07 Aug | *Avaritia* | *C. obs* O1, *C. sco* | 31.66 | 30.22 | 27.25 |
|  | 26CA 136971 | 50 | 09 Aug | *Avaritia* | *C. obs* O1, *C. sco*, *C. chi*, *C. dew* | 38.77 | 30.48 | 27.89 |
|  | 26CA 137021 | 38 | 09 Aug | *Avaritia* | *C. obs* O1, *C. sco* | 40.25 | 37.51 | 35.26 |
|  | 26CA 137289 | 43 | 11 Aug | *Avaritia* | *C. obs* O1 | 34.92 | 32.01 | 30.03 |
|  | 26CA 137442 | 50 | 14 Aug | *Avaritia* | *C. obs* O1 | 31.67 | 29.41 | 26.64 |
|  | 26CA 137492 | 50 | 14 Aug | *Avaritia* | *C. obs* O1, *C. sco* | 41.12 | 32.11 | 30.24 |
|  | 26CA 137552 | 23 | 14 Aug | *Avaritia* | *C. obs* O1 | 34.87 | 30.15 | 28.27 |
|  | 26CA 138159 | 50 | 15 Aug | *Avaritia* | *C. obs* O1, *C. sco* | 38.12 | 29.97 | 26.06 |
|  | 26CA 138209 | 8 | 15 Aug | *Avaritia* | *C. obs* O1, *C. sco* | 37.14 | no Cq | 36.93 |
|  | 26CA 138217 | 19 | 15 Aug | *Avaritia* | *C. obs* O1, *C. sco* | 29.75 | 28.81 | 26.66 |
|  | 26CA 138622 | 50 | 16 Aug | *Avaritia* | *C. obs* O1, *C. sco* | 29.37 | 27.12 | 24.58 |
|  | 26CA 138672 | 20 | 16 Aug | *Avaritia* | *C. obs* O1, *C. sco*, *C. dew* | 33.24 | 28.39 | 25.90 |
|  | 26CA 138998 | 30 | 17 Aug | *Avaritia* | *C. obs* O1, *C. sco* | 29.74 | 28.84 | 26.20 |
|  | 26CA 139155 | 50 | 18 Aug | *Avaritia* | *C. obs* O1, *C. sco* | 29.05 | 26.15 | 23.94 |
|  | 26CA 139205 | 50 | 18 Aug | *Avaritia* | *C. obs* O1, *C. sco* | 29.52 | 27.09 | 24.66 |
|  | 26CA 139255 | 50 | 18 Aug | *Avaritia* | *C. obs* O1, *C. sco* | 41.28 | 29.06 | 25.86 |
|  | 26CA 139305 | 50 | 18 Aug | *Avaritia* | *C. obs* O1, *C. sco* | 30.19 | 27.46 | 25.25 |
|  | 26CA 139405 | 50 | 18 Aug | *Avaritia* | *C. obs* O1, *C. sco* | 29.25 | 27.40 | 24.82 |
|  | 26CA 139503 | 31 | 18 Aug | *Avaritia* | *C. obs* O1, *C. sco* | 31.45 | 29.67 | 27.16 |

The majority of the tested pools (n=2,063) comprised *Culicoides* species of the subgenus *Avaritia* (80.1%). In contrast, 511 tested pools (19.9%) contained species of the subgenus *Culicoides*. Of all SHAV-RNA-positive pools, only one included species belonging to the subgenus *Culicoides*, while 77 belonged to the subgenus *Avaritia*. In the species-specific PCR for the subgenus *Avaritia*, *Culicoides obsoletus* (Meigen) was detected in all SHAV-EU1 RNA positive pools. Furthermore, *Culicoides scoticus* (Downes & Kettle) was detected in 56 pools (72.7%), *Culicoides dewulfi* (Goetghebuer) in 16 pools (20.8%) and *Culicoides chiopterus* (Meigen) in five (6.5%) of the positive subgenus *Avaritia* pools. The only SHAV RNA-positive pool of the subgenus *Culicoides* comprised the taxa *Culicoides punctatus* (Meigen), *Culicoides newsteadi* (Austen) haplotype N1 and *Culicoides lupicaris* (Downes & Kettle) haplotype L1.

## Discussion

In this study, we screened *Culicoides* biting midges from southern Germany for the two newly introduced clades SHAV-EU1 and -EU2, in order to determine the likely date of virus introduction and the species of biting midges possibly responsible for virus spread, as well as for SBV, BTV and EHDV.

All tested pools from March, April and May were found to be negative for SHAV RNA, although a greater number of tested *Culicoides* were caught from April and May than from June to August. This result suggests that SHAV-EU1 was not yet circulating in the *Culicoides* population, or was circulating only to a very limited extent. The first SHAV-EU1 RNA-positive pool was found in biting midges collected in early June 2026. This finding is consistent with the first appearance of clinical signs indicative for SHAV infections in mid-June in Germany, France and Switzerland [1,3,4]. It supports the hypothesis that SHAV-EU1 was introduced to central Europe before June - e.g. in May - and subsequently replicated in the native *Culicoides* population, with an increasing circulation over the summer months. However, it cannot be ruled out, that SHAV-EU1 had already been introduced and spread at a low level in late autumn 2025, causing a smaller outbreak that went unnoticed, before reappearing in 2026 with a more widespread massive outbreak. To investigate the potential introduction of SHAV-EU1 in 2025, one option would be to screen *Culicoides* pools collected in the scope of our monitoring programme in Germany in late summer and autumn 2025. Another option would be to conduct serological testing on ruminant samples that were collected for routine diagnostics in 2025.

Most SHAV-EU1 RNA-positive pools were found in August 2026. This matches the findings of previous *Culicoides* monitoring studies in Germany, where the infection prevalence of *Culicoides*-borne viruses such as SBV and BTV also increased during the summer months [24,35]. In a mild climate, such as in Germany, high temperatures are present in summer, and the activity and reproduction rate of *Culicoides* as well as virus replication in the vectors increases during those months as temperatures rise [36,37]. Therefore, the chances of virus transmission by *Culicoides* are highest during the summer months, and 2026 provided special conditions with extreme summer temperatures (source: Deutscher Wetterdienst). Although the average temperature in the southern German federal states in June, July and August was about 20°C (Figure 2), the summer of 2026 was particularly noteworthy for a large number of consecutive days with temperatures above 30°C (source: Deutscher Wetterdienst).

The detection of SHAV-EU1 in *Culicoides* pools in southern Germany matches with reported cases of SHAV-EU1 in domestic ruminants and horses in this region [1,6]. Furthermore, the absence of SHAV-EU2 in *Culicoides* caught in southern Germany is consistent with the initially known distribution pattern, as SHAV-EU2 has been found in ruminants only in northern and western Germany [2]. In two of the pools, RNA from the SHAV-EU1 L-segment was detected, but not from the M-segment (Table 2). However, since no SHAV-EU2 RNA was found in these pools either, and these pools exhibited very high Cq-values, this result is likely due to a lower detection limit of the specific PCR for the M-segment.

None of the pools tested positive for SBV, BTV or EHDV. For EHDV, the result is consistent with the current epidemiological situation in Europe, since EHDV has not yet been detected in Germany. For SBV and BTV, however, a few positive *Culicoides* pools could have been expected. Since the first detection in 2011, SBV cases in ruminants were reported annually, and SBV was detected every year in *Culicoides* throughout the monitoring programme since 2019 [24]. It is possible that a major SBV outbreak occurred in southern Germany in 2025, leading to a large population of seropositive ruminants. This may have prevented SBV from circulating intensively in the *Culicoides* population in 2026 in the study region. The missing detection of BTV in the pools is surprising since two different strains of BTV-8 currently circulate in Germany, with 260 reported ruminant cases in the southern federal states from January to September 2026 (source: German animal disease reporting system). However, for BTV, former monitoring studies showed that even if there are reported cases in close proximity to monitored livestock farms, the infection prevalence in the *Culicoides* biting midges seems to be too low to detect the virus in pooled samples [24].

Nonetheless, the complete lack of SBV and BTV-RNA detection in the pools poses the question if there are ongoing oppression mechanisms, such as superinfection exclusion of the different viruses in the vectors. For BTV and SBV this seems to be unlikely since they have been found co-circulating in former studies [35]. However, the situation may be different for SHAV and BTV or SHAV and SBV, respectively. To elucidate a potential mutual oppression of the two orthobunyaviruses SBV and SHAV as well as of viruses of different virus orders such as SHAV and BTV, experimental infection studies with a co-infection of *Culicoides* with both viruses have to be carried out.

All but one of the SHAV-EU1 RNA-positive pools included *Culicoides* species belonging to the subgenus *Avaritia*, indicating that the species of this subgenus, especially *C. obsoletus*, play a more prominent role in the transmission of SHAV-EU1 than those of the subgenus *Culicoides*. This finding is in line with a recently published study of SHAV-EU1 detection in *Culicoides* species in Switzerland, where *C. obsoletus* was the most abundant species in the positive pools as well [23]. However, in our study there is a large discrepancy between the number of tested subgenus *Culicoides* pools and the number of tested subgenus *Avaritia* pools, which could lead to a potential biased result with an overrepresentation of the subgenus *Avaritia* in the SHAV-EU1 RNA-positive pools. Furthermore, the mere detection of viral RNA in *Culicoides* pools does not prove the potential to transmit. In order to demonstrate vector competence, the virus has to be shown to replicate in the salivary glands of the biting midge [38]. Notwithstanding, the low Cq-values detected in the subgenus *Avaritia*-pools suggest these biting midge species to be important actors in SHAV transmission and epidemiology [38].

In conclusion, the ongoing *Culicoides* monitoring programme enabled us to investigate the emergence of SHAV rapidly by testing archived samples, including pools collected before the anticipated introduction of SHAV-EU1 in June 2026. Our findings demonstrate the circulation of SHAV-EU1 in *Culicoides* from early June to August 2026 in southern Germany, while none of the other *Culicoides*-borne viruses could be detected in the tested pools. The predominance of *Avaritia* species among SHAV-EU1 RNA-positive pools makes this subgenus a priority for studies on vector competence.

## Declarations

## Acknowledgements

We thank the technical staff of the working groups from FLI: Bianka Hillmann, Antonia El-Doukhi, Janina Bugenhagen and Doreen Schulz; and from ZALF: Oliver Tauchmann, Andreas Graeben, Sebastian Schuran and Sabine Siewert for their excellent assistance and support.

## Declaration of interest statement

The authors declare that they have no competing interests.

## Funding

This work was supported by the German Federal Ministry of Agriculture, Food and Regional Identity (BMLEH) through the Federal Office for Agriculture and Food (BLE), grant number 28N207601 (FLI) and 28N207602 (ZALF). The funder had no role in the conceptualization, design, data collection, analysis, decision to publish, or preparation of the manuscript.

## Notes

### Competing Interest Statement

The authors have declared no competing interest.

